# Host de novo pyrimidine biosynthesis determines fluoropyrimidine sensitivity in *Caenorhabditis elegans*

**DOI:** 10.64898/2026.12.29.777306

**Authors:** Shivani Gahlot, Ankita Priydarshini, Sadhan Das, Jogender Singh

## Abstract

The fluoropyrimidines 5-fluoro-2′-deoxyuridine (FUdR) and 5-fluorouracil (5-FU) are antimetabolite chemotherapeutics whose clinical utility is limited by toxicity and drug resistance. Although bacterial metabolism profoundly influences fluoropyrimidine toxicity in *Caenorhabditis elegans*, the host genetic determinants of drug sensitivity remain incompletely understood. Here, using a forward genetic screen in *C. elegans*, we identify five independent dominant alleles of *pyr-1*, which encodes the ortholog of mammalian CAD, a multifunctional enzyme that catalyzes the first three steps of de novo pyrimidine biosynthesis. The mutants exhibit resistance to both FUdR and 5-FU. RNA interference-mediated knockdown of *pyr-1* suppresses FUdR resistance, whereas animals carrying loss-of-function alleles of *pyr-1* exhibit hypersensitivity to FUdR, suggesting that the dominant mutations confer a gain of function. Supplementation with uracil or orotate, but not thymine, thymidine, dihydroorotate, or other nucleobases and nucleosides tested, alleviates FUdR-induced developmental arrest in wild-type animals. Notably, FUdR remains toxic to animals fed killed bacteria, and both *pyr-1*-mediated resistance and uracil-mediated protection persist under these conditions. Uracil supplementation also alleviates FUdR toxicity in human HeLa cells. Together, our findings establish host de novo pyrimidine biosynthesis as a determinant of fluoropyrimidine sensitivity and demonstrate that the protection conferred by *pyr-1* mutations and uracil supplementation is independent of viable dietary bacteria.

## Introduction

Fluoropyrimidines, including 5-fluorouracil (5-FU) and 5-fluoro-2′-deoxyuridine (FUdR; floxuridine), are pyrimidine analogs used in cancer chemotherapy (Longley et al. 2003; Vodenkova et al. 2020). Their conversion to nucleotide metabolites perturbs DNA and RNA metabolism (Parker and Cheng 1990; Walter and Herr 2022). Despite their longstanding clinical use, fluoropyrimidines have a narrow therapeutic index, and treatment outcomes are influenced by both toxicity and drug resistance (Capitain et al. 2008; Offer and Diasio 2016; Gmeiner and Okechukwu 2023). Identifying the metabolic and genetic determinants of fluoropyrimidine sensitivity is therefore important for explaining variation in drug responses.

Fluoropyrimidines can exert toxicity through distinct but interconnected mechanisms. FUdR is phosphorylated to 5-fluoro-2′-deoxyuridine monophosphate (FdUMP), which forms a stable ternary complex with thymidylate synthase (TS) and 5,10-methylenetetrahydrofolate, thereby inhibiting the conversion of deoxyuridine monophosphate (dUMP) to deoxythymidine monophosphate (dTMP) (Reyes and Heidelberger 1965; Santi et al. 1974). Depletion of thymidine nucleotides and incorporation of uracil and fluorouracil into DNA can impair DNA replication and integrity (Longley et al. 2003).

5-FU can also be converted to fluorouridine triphosphate (FUTP) and incorporated into RNA, perturbing RNA metabolism and ribosome biogenesis (Kufe and Major 1981; Ghoshal and Jacob 1994; Chalabi-Dchar et al. 2021). Recent work in colorectal cancer models highlights RNA damage as a major contributor to 5-FU cytotoxicity (Chen et al. 2024). In contrast, FUdR is generally considered predominantly DNA-directed in mammalian cells (Yoshida et al. 1980; Chen et al. 2024), although its conversion to 5-FU provides a potential route into ribonucleotide metabolism.

Studies in *Caenorhabditis elegans* have revealed an important role for bacterial metabolism in determining fluoropyrimidine toxicity. Genetic screens in *Escherichia coli* identified bacterial pyrimidine ribonucleotide metabolism as a major determinant of host sensitivity to FUdR and 5-FU (García-González et al. 2017; Scott et al. 2017). Dietary thymidine enhances bacterial conversion of FUdR to fluorouridine monophosphate (FUMP), whereas dietary serine potentiates toxicity through a distinct mechanism involving diminished bacterial provision of nucleotides (Ke et al. 2020). These studies illustrate that the contribution of different nucleotide metabolic pathways to drug toxicity can depend on the host-microbe-diet context.

Host genetic variation also influences fluoropyrimidine responses, although the genetic determinants of drug sensitivity remain incompletely understood. Variants in dihydropyrimidine dehydrogenase, TS, and thymidine phosphorylase alter 5-FU handling and account for only part of the clinical variability in toxicity and resistance (Offer and Diasio 2016; Bertholee et al. 2017; Gmeiner and Okechukwu 2023). Moreover, perturbations of host and bacterial pyrimidine metabolism can have contrasting effects on fluoropyrimidine sensitivity. Deletion of bacterial de novo pyrimidine biosynthesis genes sensitizes *C. elegans* to FUdR, whereas knockdown of *umps-1*, the host gene encoding uridine monophosphate (UMP) synthase, confers resistance to 5-FU (Kim et al. 2009; García-González et al. 2017). Host determinants therefore cannot be inferred from the bacterial pathway, and unbiased genetics in a whole animal offers a direct route to finding them (Singh 2021).

In this study, we performed a forward genetic screen in *C. elegans* to identify host determinants of FUdR sensitivity. We isolated five independent dominant alleles of *pyr-1*, which encodes the ortholog of mammalian CAD (carbamoyl-phosphate synthetase 2, aspartate transcarbamoylase, and dihydroorotase). Genetic perturbation of *pyr-1* and supplementation with pyrimidine metabolites revealed a protective role for host pyrimidine biosynthesis against FUdR toxicity. Furthermore, the protective effects of *pyr-1* mutations and uracil supplementation persisted in animals fed killed bacteria. Our findings reveal a host genetic mechanism that modulates fluoropyrimidine toxicity independently of viable dietary bacteria.

## Results

### A forward genetic screen identifies dominant FUdR-resistant mutants

To identify host genetic determinants of FUdR sensitivity, we first determined the concentration of FUdR that impaired *C. elegans* development on a live *E. coli* OP50 diet. At 96 h after egg laying, most wild-type N2 animals grown on 50 µM FUdR were at the first or second larval stage (L1 or L2), whereas animals grown without FUdR had reached adulthood. The developmental defect was more pronounced at higher FUdR concentrations (Fig. 1, a and b). We therefore used 50 µM FUdR for the forward genetic screen.

**Figure 1.**
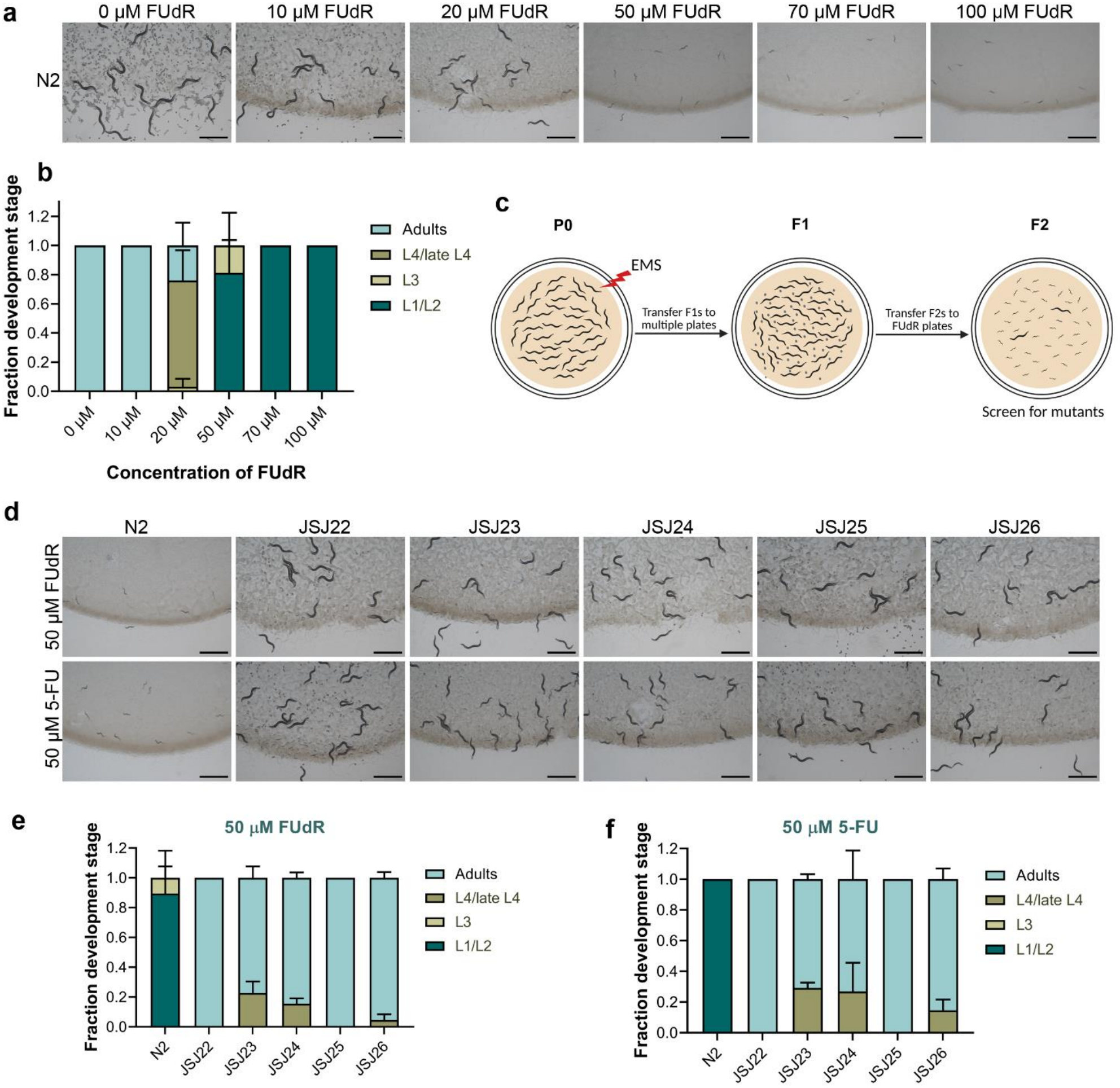
A forward genetic screen identifies dominant FUdR-resistant mutants. (a) Representative images of N2 animals grown at the indicated concentrations of 5-fluoro-2′-deoxyuridine (FUdR) on an *E. coli* OP50 diet 96 h after egg laying at 20°C. Scale bar = 1 mm. (b) Quantification of different developmental stages of wild-type N2 *C. elegans* grown at the indicated concentrations of FUdR on an *E. coli* OP50 diet 96 h after egg laying at 20°C (*n* = 3 biological replicates; animals per condition > 100 from three independent biological replicates). Error bars represent the mean ± standard deviation (SD). (c) Schematic of the forward genetic screen used to isolate mutants that developed on 50 µM FUdR. The illustration was created using BioRender. (d) Representative images of N2 and mutant animals (JSJ22-JSJ26) isolated from the forward genetic screen on 50 µM FUdR and 50 µM 5-fluorouracil (5-FU) on an *E. coli* OP50 diet 96 h after egg laying at 20°C. Scale bar = 1 mm. (e-f) Quantification of different developmental stages of N2 and mutant animals on 50 µM FUdR (e) and 50 µM 5-FU (f) on an *E. coli* OP50 diet 96 h after egg laying at 20°C (*n* = 3 biological replicates; animals per condition > 100 from three independent biological replicates). Error bars represent the mean ± SD.

We screened approximately 100,000 haploid genomes and isolated multiple FUdR-resistant mutants from the F2 generation (Fig. 1c). Most of the mutants developed to the fourth larval stage (L4) or adulthood on plates containing up to 70 µM FUdR (Supplementary Fig. 1, a and b). By crossing these mutants with wild-type males, we identified 13 mutants in which FUdR resistance was inherited as a dominant trait, five of which we characterize here (Fig. 1, d and e). These five mutants were also resistant to 5-FU (Fig. 1, d and f; Supplementary Fig. 2, a and b). Together, these results establish a set of dominant mutants that resist both FUdR and 5-FU.

### Dominant mutations in *pyr-1* confer resistance to FUdR

To identify the mutations underlying FUdR resistance, we backcrossed the mutants to the parental strain and performed whole-genome sequencing (WGS). We mapped single-nucleotide polymorphisms to the *C. elegans* reference genome and generated linkage maps. The resistance phenotype of all five mutants mapped to chromosome II, and each carried a distinct missense mutation in *pyr-1* (Fig. 2, a and b).

**Figure 2.**
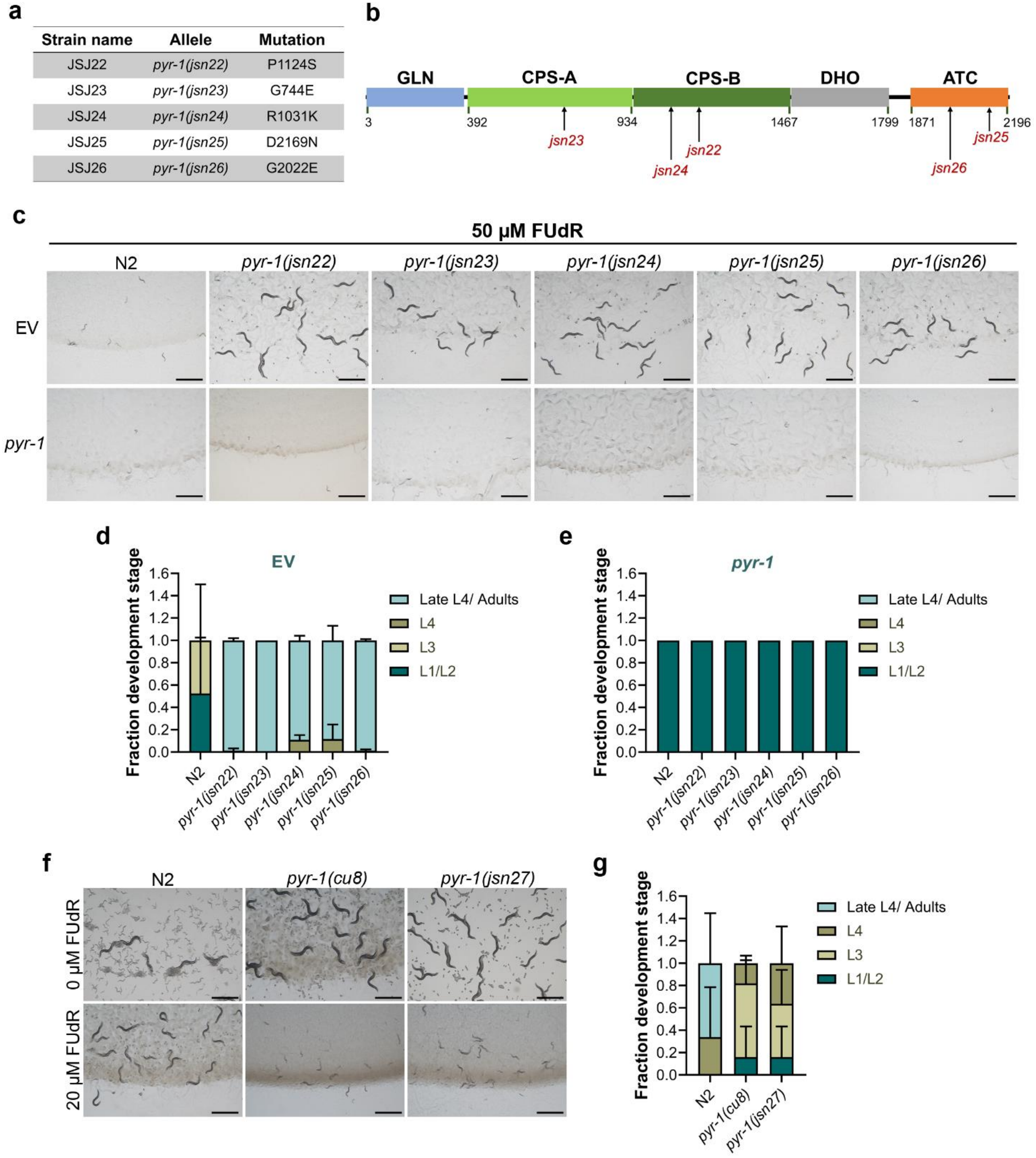
Dominant mutations in *pyr-1* confer FUdR resistance in *C. elegans*. (a) Table summarizing the alleles of *pyr-1* identified by whole-genome sequencing in the FUdR-resistant strains, with the corresponding amino acid changes in the PYR-1 protein. (b) Schematic of the PYR-1 protein showing the *pyr-1* alleles identified in the forward genetic screen mapped onto the domains of the protein. GLN, glutaminase; CPS-A, carbamoyl-phosphate synthetase A; CPS-B, carbamoyl-phosphate synthetase B; DHO, dihydroorotase; ATC, aspartate transcarbamoylase. (c) Representative images of N2 and mutant animals on 50 µM FUdR following RNAi against *pyr-1* 96 h after egg laying at 20°C. Animals grown on empty vector (EV) RNAi control are shown for comparison. Scale bar = 1 mm. (d-e) Quantification of different developmental stages of N2 and mutant animals on 50 µM FUdR after growth on EV RNAi control (d) and on *pyr-1* RNAi (e), scored 96 h after egg laying at 20°C (*n* = 3 biological replicates; animals per condition > 80 from three independent biological replicates). Error bars represent the mean ± SD. (f) Representative images of N2, *pyr-1(cu8)*, and *pyr-1(jsn27)* animals on 0 µM and 20 µM FUdR 108 h after egg laying at 20°C. Scale bar = 1 mm. (g) Quantification of different developmental stages of N2, *pyr-1(cu8)*, and *pyr-1(jsn27)* animals on 20 µM FUdR 108 h after egg laying at 20°C (*n* = 3 biological replicates; animals per condition > 100 from three independent biological replicates). Error bars represent the mean ± SD.

*pyr-1* encodes the *C. elegans* ortholog of CAD, a multifunctional enzyme that catalyzes the first three reactions of de novo pyrimidine biosynthesis (Franks et al. 2006; Li et al. 2021; Jiang et al. 2026). PYR-1 contains glutaminase (GLN), carbamoyl-phosphate synthetase A and B (CPS-A and CPS-B), dihydroorotase (DHO), and aspartate transcarbamoylase (ATC) domains (Fig. 2b). The GLN and CPS domains catalyze the synthesis of carbamoyl phosphate from glutamine, bicarbonate, and ATP. The ATC domain catalyzes the formation of carbamoyl aspartate, which is converted to dihydroorotate by the DHO domain. Downstream enzymes convert dihydroorotate to UMP, a precursor of uridine diphosphate (UDP) and uridine triphosphate (UTP). Notably, four of the five amino acid residues altered in the mutants are conserved in human CAD (Supplementary Fig. 3a).

Given the dominant inheritance of FUdR resistance, we reasoned that the mutations might confer a gain of function on PYR-1. To test whether resistance requires *pyr-1* function, we knocked down *pyr-1* by RNA interference (RNAi) in N2 and the five mutants. Whereas most mutant animals fed bacteria carrying the empty vector (EV) reached the late L4 stage or adulthood on FUdR, animals subjected to *pyr-1* RNAi remained at the L1 or L2 stage (Fig. 2, c-e). Knockdown of *pyr-1* also enhanced FUdR sensitivity in N2 animals. Notably, *pyr-1* RNAi did not appreciably impair development on nematode growth medium (NGM) plates lacking FUdR (Supplementary Fig. 3b). These results demonstrate that FUdR resistance in the mutants requires *pyr-1* function and are consistent with the mutations conferring a gain of function.

If PYR-1 protects against FUdR toxicity, reducing its function should sensitize animals to the drug. We therefore examined two loss-of-function alleles of *pyr-1*: *cu8*, which carries a His-to-Gln substitution at residue 1602 (H1602Q), and *jsn27*, which introduces a premature stop codon (W208*) and was isolated in an independent forward genetic screen. Because both mutants develop more slowly than N2 in the absence of FUdR, we scored development at 108 h after egg laying, by which time the untreated mutants had reached adulthood. On 20 µM FUdR, N2 animals reached the L4 stage or adulthood, whereas both *pyr-1* loss-of-function mutants exhibited more pronounced developmental defects (Fig. 2, f and g). Together with the phenotypes of the dominant mutants and the RNAi results, these findings support a protective role for PYR-1 against FUdR toxicity.

Because pyrimidine nucleotides synthesized through the de novo pathway serve as precursors for DNA and RNA, we asked whether FUdR resistance in the *pyr-1* mutants requires TS function. RNAi-mediated knockdown of the TS gene *tyms-1* did not abolish the ability of the *pyr-1* mutants to develop on 50 µM FUdR (Supplementary Fig. 4, a-c). Thus, resistance was maintained under the conditions of *tyms-1* knockdown used here, arguing against a simple model in which resistance arises solely through enhanced TS-dependent dTMP synthesis.

### Uracil supplementation reduces FUdR toxicity in *C. elegans*

FUdR can be metabolized through both deoxyribonucleotide and ribonucleotide metabolic pathways (Fig. 3a). In the former, FdUMP inhibits TS, leading to depletion of deoxythymidine triphosphate (dTTP) and potentially to increased incorporation of deoxyuridine triphosphate (dUTP) and fluorodeoxyuridine triphosphate (FdUTP) into DNA. Alternatively, conversion of FUdR to 5-FU allows formation of FUMP, either directly through orotate phosphoribosyltransferase activity or via fluorouridine. FUMP can be phosphorylated to fluorouridine diphosphate (FUDP) and then FUTP, which can be incorporated into RNA. Ribonucleotide reductase can also reduce FUDP to fluorodeoxyuridine diphosphate (FdUDP), linking the two pathways (Longley et al. 2003; Vodenkova et al. 2020).

**Figure 3.**
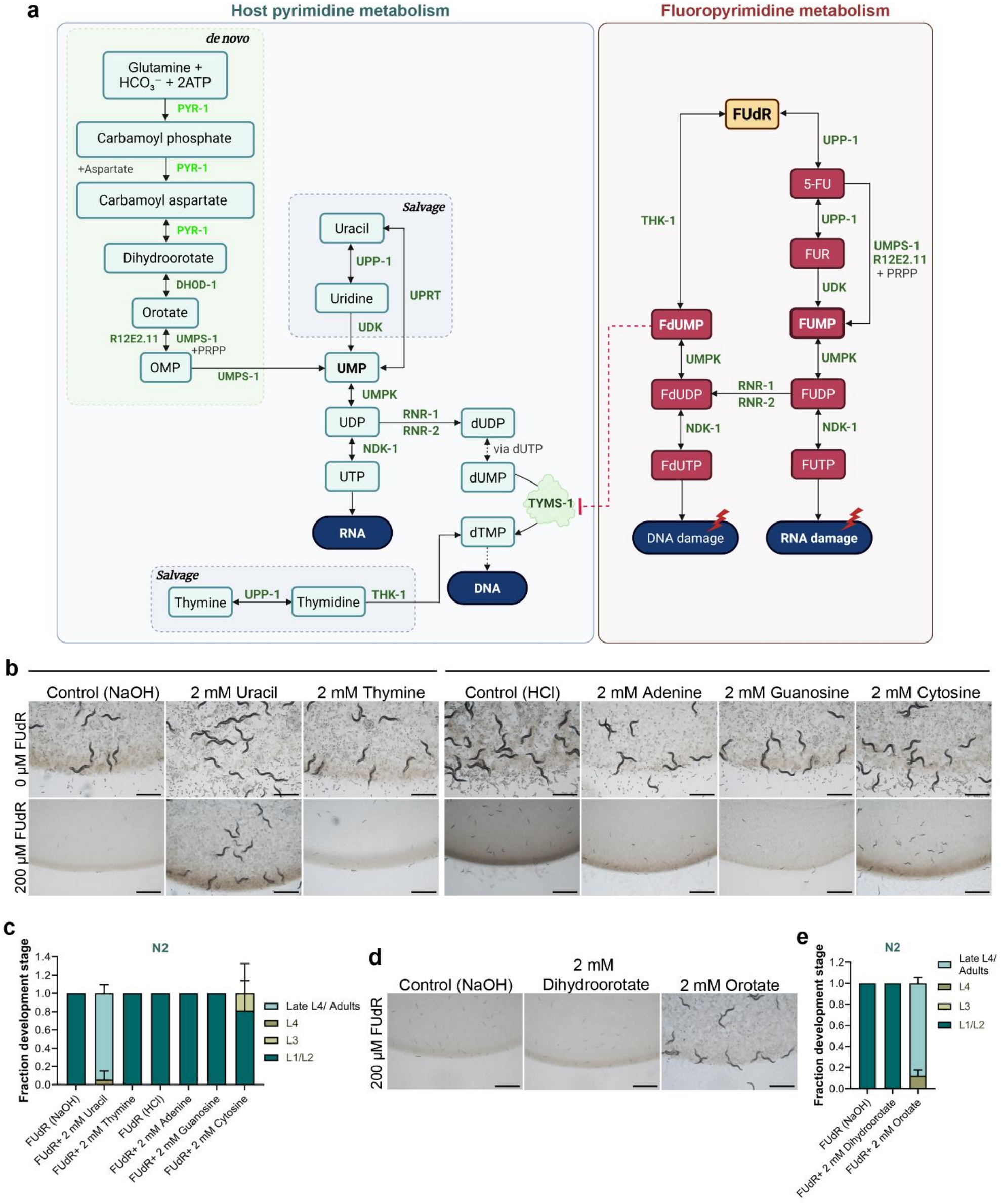
Uracil and orotate supplementation reduce FUdR toxicity in *C. elegans*. (a) Schematic of host pyrimidine (left) and fluoropyrimidine (right) metabolic pathways in *C. elegans*. The dashed red line ending in a bar denotes inhibition of TYMS-1 by FdUMP, the dashed black arrow denotes phosphorylation of dTMP to dTTP before incorporation into DNA, and the dashed black double-headed arrow denotes a conversion that proceeds through dUTP. OMP, orotidine monophosphate; UMP, uridine monophosphate; UDP, uridine diphosphate; UTP, uridine triphosphate; dUDP, deoxyuridine diphosphate; dUMP, deoxyuridine monophosphate; dUTP, deoxyuridine triphosphate; dTMP, deoxythymidine monophosphate; FUR, fluorouridine; FUMP, fluorouridine monophosphate; FUDP, fluorouridine diphosphate; FUTP, fluorouridine triphosphate; FdUMP, fluorodeoxyuridine monophosphate; FdUDP, fluorodeoxyuridine diphosphate; FdUTP, fluorodeoxyuridine triphosphate; PRPP; phosphoribosyl pyrophosphate, UDK, uridine kinase; UPRT, uracil phosphoribosyltransferase; UMPK, UMP kinase; NDK-1, nucleoside diphosphate kinase. The illustration was created using BioRender. (b) Representative images of N2 animals on plates containing 0 µM or 200 µM FUdR supplemented with 2 mM uracil, thymine, adenine, guanosine, or cytosine (NaOH, vehicle for uracil and thymine; HCl, vehicle for adenine, guanosine, and cytosine) 96 h after egg laying at 20°C. Scale bar = 1 mm. (c) Quantification of different developmental stages of N2 animals on 200 µM FUdR plates supplemented with 2 mM uracil, thymine, adenine, guanosine, or cytosine, together with the NaOH and HCl vehicle controls, 96 h after egg laying at 20°C (*n* = 3 biological replicates; animals per condition > 100 from three independent biological replicates). Error bars represent the mean ± SD. (d) Representative images of N2 animals on plates containing 200 µM FUdR supplemented with 2 mM dihydroorotate or orotate 96 h after egg laying at 20°C. NaOH was used as the vehicle control. Scale bar = 1 mm. (e) Quantification of different developmental stages of N2 animals on 200 µM FUdR plates supplemented with 2 mM dihydroorotate or orotate 96 h after egg laying at 20°C (*n* = 3 biological replicates; animals per condition > 100 from three independent biological replicates). Error bars represent the mean ± SD.

Given the protective role of PYR-1, we asked whether supplementing the diet with nucleobases or nucleosides could alleviate FUdR toxicity. Previous studies have shown that uracil supplementation mitigates FUdR toxicity in *C. elegans* fed live bacteria (García-González et al. 2017). We examined whether this protection was specific to uracil and whether precursors of thymidine nucleotides afforded comparable protection. Uracil can contribute to UMP synthesis through the pyrimidine salvage pathway (Fig. 3a). Whereas N2 animals grown on 200 µM FUdR remained at the larval stages, supplementation with 2 mM uracil restored development to adulthood (Fig. 3, b and c).

None of the other nucleobases or nucleosides tested at 2 mM (adenine, guanosine, cytosine, and thymine) afforded comparable protection (Fig. 3, b and c). Because the *C. elegans* uridine phosphorylase UPP-1 exhibits thymidine phosphorylase activity *in vitro* (Kim et al. 2009), thymine could potentially contribute to thymidine nucleotide synthesis. To test this pathway more directly, we supplemented the plates with thymidine. Thymidine supplementation also failed to rescue development (Supplementary Fig. 5, a and b). Thus, under our experimental conditions, supplementation with uracil, but not thymine or thymidine, alleviated FUdR toxicity, pointing to a role for pyrimidine ribonucleotide metabolism in protection against the drug.

### Orotate, but not dihydroorotate, reduces FUdR toxicity

Uracil contributes to pyrimidine nucleotide synthesis via the salvage pathway, whereas PYR-1 acts in the de novo pathway. We therefore asked whether supplementation with intermediates of the de novo pathway could also alleviate FUdR toxicity. Dihydroorotate, the product of PYR-1, is oxidized to orotate by dihydroorotate dehydrogenase. UMP synthase then converts orotate to UMP via orotidine monophosphate (OMP). We assessed the development of N2 animals on 200 µM FUdR in the presence of 2 mM orotate or dihydroorotate.

Orotate supplementation restored development to adulthood, whereas dihydroorotate supplementation did not (Fig. 3, d and e). Thus, supplementation with an intermediate of de novo pyrimidine biosynthesis downstream of PYR-1 is sufficient to alleviate FUdR toxicity. Whether the lack of protection afforded by dihydroorotate reflects differences in uptake or metabolic conversion remains unclear.

### *pyr-1* mutants resist fluoropyrimidines in the absence of viable dietary bacteria

Bacterial conversion of FUdR to FUMP contributes to FUdR toxicity in *C. elegans* (García-González et al. 2017; Scott et al. 2017; Ke et al. 2020). We therefore asked whether the FUdR resistance of the *pyr-1* mutants depends on the presence of viable bacteria.

We assessed the development of N2 animals on FUdR using kanamycin-killed *E. coli* OP50 as the food source. Notably, FUdR impaired *C. elegans* development even when the animals were fed killed bacteria (Fig. 4, a and b). However, higher concentrations of FUdR were required to elicit comparable developmental defects on killed bacteria than on live bacteria, consistent with the previously reported contribution of bacterial metabolism to FUdR toxicity.

**Figure 4.**
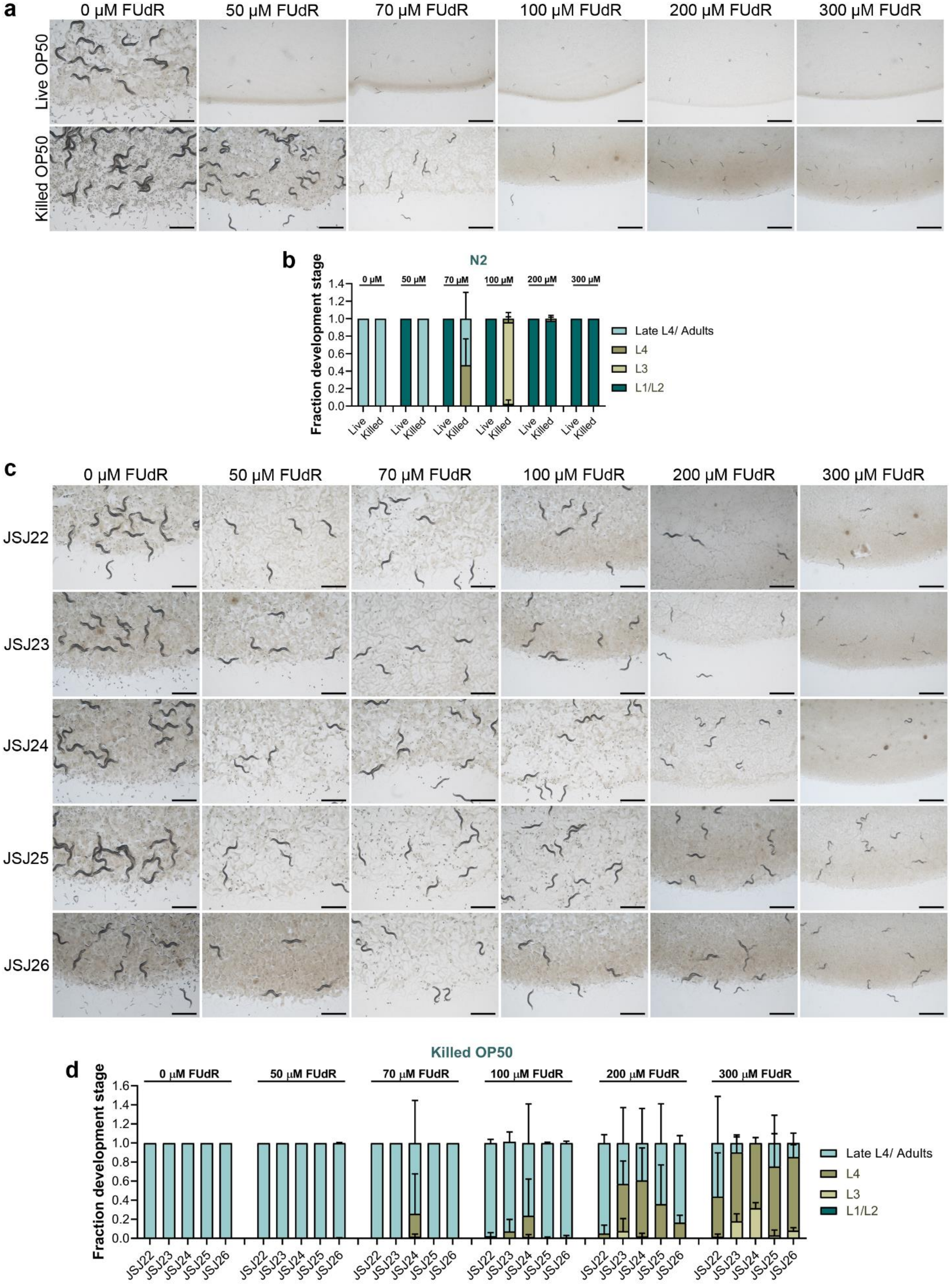
*pyr-1* mutants resist FUdR in the absence of viable dietary bacteria. (a) Representative images of N2 animals grown on plates containing the indicated concentrations of FUdR and seeded with either live or kanamycin-killed *E. coli* OP50, 96 h after egg laying at 20°C. Scale bar = 1 mm. (b) Quantification of different developmental stages of N2 animals grown on plates containing the indicated concentrations of FUdR and seeded with either live or kanamycin-killed *E. coli* OP50, 96 h after egg laying at 20°C (*n* = 3 biological replicates; animals per condition > 100 from three independent biological replicates). Error bars represent the mean ± SD. (c) Representative images of mutant animals grown on plates containing the indicated concentrations of FUdR and seeded with kanamycin-killed *E. coli* OP50, 96 h after egg laying at 20°C. Scale bar = 1 mm. (d) Quantification of different developmental stages of mutant animals grown on plates containing the indicated concentrations of FUdR and seeded with kanamycin-killed *E. coli* OP50, 96 h after egg laying at 20°C (*n* = 3 biological replicates; animals per condition > 100 from three independent biological replicates). Error bars represent the mean ± SD.

We next examined the development of the *pyr-1* mutants on FUdR in the presence of killed bacteria. At 200 µM FUdR, most mutant animals developed to the L4 stage or adulthood, whereas N2 animals remained at the L1 or L2 stage (Fig. 4, a-d). The *pyr-1* mutants also exhibited resistance to 5-FU on killed bacteria (Supplementary Fig. 6, a and b). Together, these findings demonstrate that fluoropyrimidine toxicity and *pyr-1*-mediated resistance do not require viable dietary bacteria.

### Uracil supplementation alleviates FUdR toxicity on killed bacteria and mitigates FUdR effects in human cells

Because dietary bacteria can metabolize exogenous pyrimidines, we asked whether protection afforded by uracil requires viable bacteria. N2 animals fed kanamycin-killed *E. coli* OP50 developed considerably better on FUdR plates supplemented with uracil than on plates containing FUdR alone. None of the other nucleobases or nucleosides tested afforded comparable protection (Fig. 5, a and b). Thus, uracil-mediated protection against FUdR toxicity does not require viable dietary bacteria.

**Figure 5.**
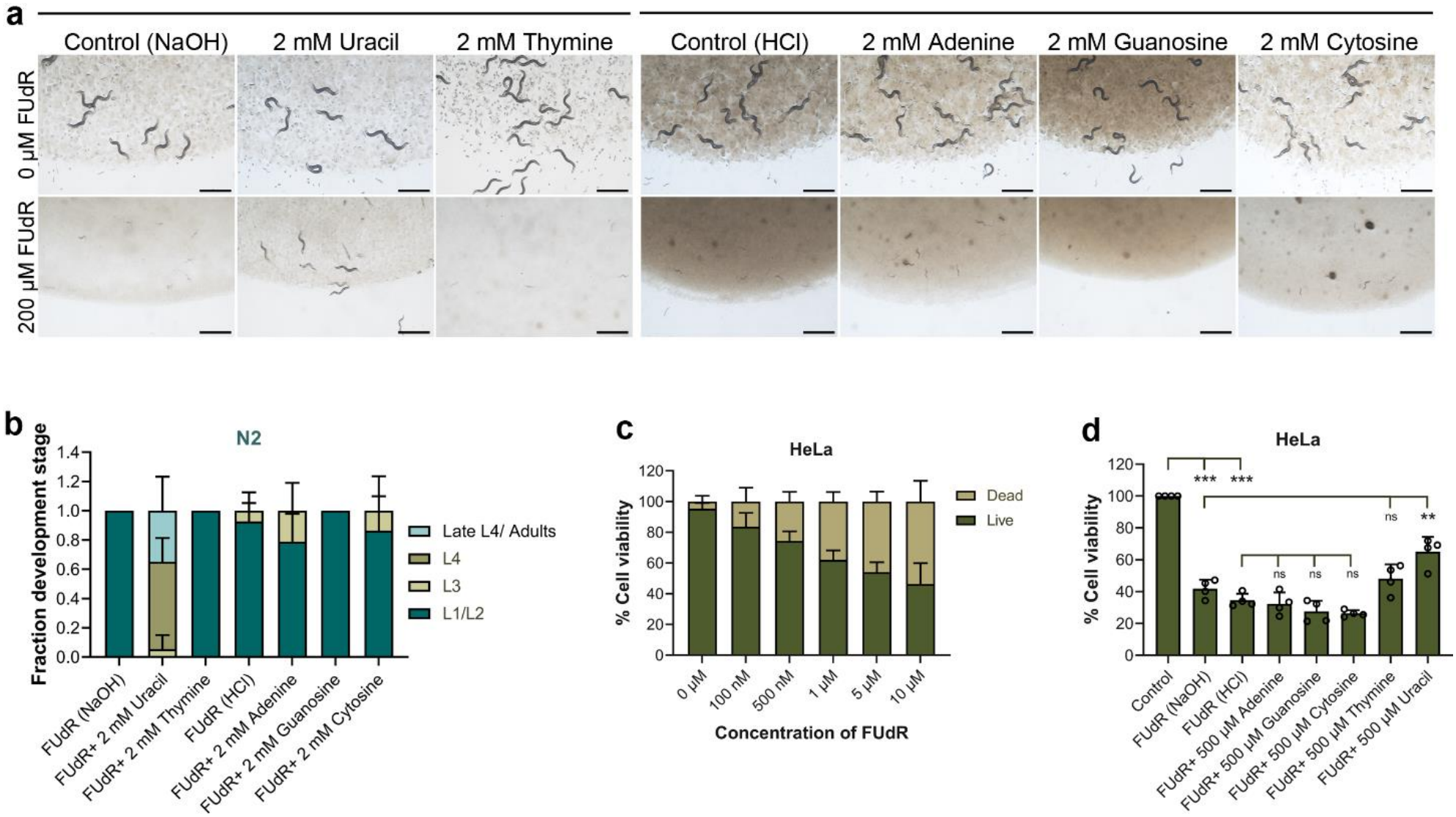
Uracil supplementation alleviates FUdR toxicity on killed bacteria and mitigates FUdR-induced effects in HeLa cells. (a) Representative images of N2 animals fed kanamycin-killed *E. coli* OP50 on plates containing 0 µM or 200 µM FUdR, supplemented with 2 mM uracil, thymine, adenine, guanosine, or cytosine (NaOH, vehicle for uracil and thymine; HCl, vehicle for adenine, guanosine, and cytosine) 96 h after egg laying at 20°C. Scale bar = 1 mm. (b) Quantification of different developmental stages of N2 animals fed kanamycin-killed *E. coli* OP50 on 200 µM FUdR plates supplemented with 2 mM uracil, thymine, adenine, guanosine, or cytosine (NaOH, vehicle for uracil and thymine; HCl, vehicle for adenine, guanosine, and cytosine) 96 h after egg laying at 20°C (*n* = 3 biological replicates; animals per condition > 100 from three independent biological replicates). Error bars represent the mean ± SD. (c) Quantification of viable HeLa cells by trypan blue exclusion after exposure to the indicated concentrations of FUdR for 72 h (*n* = 3 biological replicates). Error bars represent the mean ± SD. (d) Quantification of viable HeLa cells co-treated with 5 µM FUdR and 500 µM uracil, thymine, adenine, guanosine, or cytosine for 72 h. FUdR with NaOH was the control for uracil and thymine, and FUdR with HCl was the control for adenine, guanosine, and cytosine. \*\**P* < 0.01, \*\*\**P* < 0.001, and ns, nonsignificant, via ordinary one-way ANOVA followed by Dunnett’s multiple comparisons test (*n* = 4 biological replicates). Error bars represent the mean ± SD.

We next asked whether uracil supplementation also alleviates FUdR-induced toxicity in human cells. We exposed HeLa cells to increasing concentrations of FUdR for 72 h and assessed cell viability by trypan blue exclusion. The percentage of viable cells decreased in a concentration-dependent manner, with approximately half of the cells remaining viable at 5 µM FUdR (Fig. 5c). We then co-treated HeLa cells with 5 µM FUdR and 500 µM adenine, cytosine, guanosine, uracil, or thymine and assessed cellular metabolic activity using the 3-(4,5-dimethylthiazol-2-yl)-2,5-diphenyltetrazolium bromide (MTT) assay. Of these compounds, only uracil significantly increased the MTT signal relative to its corresponding FUdR-treated vehicle control (Fig. 5d). These findings reveal a similar protective effect of uracil in *C. elegans* and human cells.

## Discussion

Using an unbiased forward genetic screen in *C. elegans*, we identified five independent dominant mutations in *pyr-1* that confer resistance to FUdR and 5-FU. PYR-1 is the ortholog of mammalian CAD, which catalyzes the first three steps of de novo pyrimidine biosynthesis. The resistance of the mutants was suppressed by *pyr-1* RNAi, and loss-of-function mutants exhibited enhanced sensitivity to FUdR, consistent with the dominant alleles conferring a gain of function. Notably, *pyr-1*-mediated resistance persisted on killed bacteria. Our findings thus reveal a role for host de novo pyrimidine biosynthesis in modulating fluoropyrimidine toxicity independently of viable dietary bacteria.

An earlier genetic screen in *C. elegans* identified loss-of-function mutations in *upp-1* that confer resistance to 5-FU; knockdown of UMP kinase and UMP synthase also conferred resistance (Kim et al. 2009). Whereas these perturbations may limit drug activation, our findings suggest that enhancing the capacity for de novo pyrimidine biosynthesis can protect against fluoropyrimidines. One potential point of convergence is UMP synthase, whose orotate phosphoribosyltransferase activity converts orotate to OMP and can also activate 5-FU to FUMP (Sakamoto et al. 2007). Orotate supplementation may reduce drug activation by competing at this step or increase the availability of endogenous nucleotides that compete with fluorinated metabolites. These mechanisms are not mutually exclusive and remain to be tested.

How might the dominant mutations in *pyr-1* protect animals? CAD activity is regulated by the allosteric inhibitor UTP, the allosteric activator phosphoribosyl pyrophosphate (PRPP), and growth signaling pathways that modulate pyrimidine biosynthesis (Graves et al. 2000; Ben-Sahra et al. 2013; Robitaille et al. 2013; Del Caño-Ochoa and Ramón-Maiques 2021; Li et al. 2021; Shin et al. 2023). Mutations that alter this regulation could enhance pyrimidine availability without markedly affecting development under basal conditions.

Interestingly, a dominant mutation in *rudimentary*, the *Drosophila* CAD gene, confers resistance to several pyrimidine analogs, including 5-FU, and reduces feedback inhibition of carbamoyl-phosphate synthetase by UTP (Piškur et al. 1993). This mutation results in a Glu-to-Lys substitution within the second ATP-binding region of the CPS domain (Simmons et al. 1999). Two of the PYR-1 residues altered in our mutants, P1124 and R1031, align with human CAD residues P1122 and R1029, respectively, in or near the ATP-binding region. Thus, altered UTP-mediated feedback regulation is a plausible mechanism for resistance in at least some of our mutants.

Two of the mutations in the ATC domain could affect catalysis or protein regulation. Altered protein stability is another possibility, given that CAD undergoes caspase-3-mediated cleavage in human cells exposed to chemotherapeutics, including 5-FU, and that preventing this cleavage confers resistance to chemotherapy (Ma et al. 2025). Our genetic data do not establish the biochemical basis of resistance. Measuring PYR-1 activity, UTP sensitivity, and pyrimidine nucleotide levels and flux in the mutants would help distinguish among these possibilities.

The protection afforded by uracil and orotate, but not thymine or thymidine, and the persistence of resistance upon *tyms-1* knockdown suggest that FUdR toxicity cannot readily be explained by a block in thymidine nucleotide synthesis alone. Distinct RNA- and DNA-directed mechanisms have been described for 5-FU (Hoskins and Scott Butler 2007; Chen et al. 2024), and the relative contributions of these mechanisms may vary with metabolic context. In particular, pyrimidine ribonucleotides can also supply the deoxyribonucleotide pool, and the absence of thymidine-mediated rescue may reflect limitations in uptake or metabolism. Moreover, RNAi may not completely eliminate TS activity. Direct measurements of fluorinated nucleotide pools, their incorporation into RNA and DNA, and TS inhibition will be required to establish the predominant route of FUdR toxicity under our conditions.

An important finding of our study is that host pyrimidine biosynthesis modulates fluoropyrimidine sensitivity independently of viable dietary bacteria. Previous studies have established that bacterial metabolism profoundly influences fluoropyrimidine toxicity in *C. elegans* through drug conversion and modulation of nucleotide availability (García-González et al. 2017; Scott et al. 2017; Ke et al. 2020). Our findings complement these studies by identifying a host genetic determinant of fluoropyrimidine sensitivity. Although FUdR was more toxic to animals fed live bacteria than to those fed killed bacteria, both *pyr-1*-mediated resistance and uracil-mediated protection persisted in the absence of viable dietary bacteria. These findings support a host-intrinsic mechanism of protection against fluoropyrimidines. The protective effect of uracil in HeLa cells further suggests that the modulation of FUdR sensitivity by pyrimidine availability is not restricted to *C. elegans*.

Our results may also have implications for understanding fluoropyrimidine resistance in cancer. Increased de novo pyrimidine biosynthesis has been implicated in resistance to pyrimidine analogs in other contexts, including resistance to decitabine and azacitidine in leukemia models (Biswas et al. 2025). Moreover, amplification of CAD confers resistance to the CAD inhibitor N-(phosphonacetyl)-L-aspartate in cultured cells (Wahl et al. 1979). The conservation of four of the five altered PYR-1 residues in human CAD raises the question of whether analogous changes in CAD function modulate fluoropyrimidine sensitivity in mammalian cells. Testing this possibility could inform studies of combination therapies targeting pyrimidine biosynthesis.

Notably, uracil is used in combination with tegafur in the oral fluoropyrimidine formulation UFT, in which it inhibits 5-FU catabolism (Hoff et al. 1999). In contrast, uracil supplementation mitigated FUdR-induced effects on HeLa cells in our assays. This raises the possibility that uracil can influence fluoropyrimidine responses through opposing metabolic effects, depending on the cellular context. Together, our findings highlight the importance of host pyrimidine metabolism in determining fluoropyrimidine sensitivity and provide a genetic framework for investigating how nucleotide biosynthesis influences the response to these widely used drugs.

## Materials and methods

### *C. elegans* strains and growth conditions

*C. elegans* hermaphrodites were maintained at 20°C on nematode growth medium (NGM) plates seeded with *E. coli* OP50 as the food source unless otherwise indicated. Bristol N2 was used as the wild-type control. The following strains carrying dominant alleles of *pyr-1* were generated in this study: JSJ22 *pyr-1(jsn22)*, JSJ23 *pyr-1(jsn23)*, JSJ24 *pyr-1(jsn24)*, JSJ25 *pyr-1(jsn25)*, and JSJ26 *pyr-1(jsn26)*. JSJ27 *pyr-1(jsn27)*, which carries a loss-of-function allele (W208*), was isolated in an independent forward genetic screen and will be described elsewhere. OK286 *pyr-1(cu8)* was obtained from the Caenorhabditis Genetics Center (University of Minnesota, Minneapolis, MN, USA). *pyr-1(cu8)* is a spontaneous loss-of-function allele that causes partially penetrant maternal-effect lethality (Franks et al. 2006), and *pyr-1(cu8)* and *pyr-1(jsn27)* animals develop more slowly than wild-type N2 animals.

### Preparation of NGM plates with different supplements

Uracil (#U1128), adenine (#A2786), thymine (#T0895), cytosine (#C3506), and guanosine (#G6264) were obtained from Sigma-Aldrich. Thymidine (#20724) was obtained from Sisco Research Laboratories. Orotic acid (#BD22060) and dihydroorotic acid (#BD136055) were obtained from BLDpharma. 5-Fluoro-2′-deoxyuridine (FUdR) (#L16497.ME) was obtained from Thermo Scientific, and 5-fluorouracil (5-FU, #PCT1139) was obtained from HiMedia. Stock solutions of FUdR and 5-FU were prepared in water and DMSO, respectively. Stock solutions for adenine, guanosine, and cytosine were prepared in 0.5 M HCl, and stock solutions of uracil, thymine, thymidine, orotate, and dihydroorotate were prepared in 1 M NaOH. The supplements were added to the molten NGM, cooled to approximately 55°C, immediately before pouring the plates, to obtain the desired final concentration. Control plates received an equal volume of the corresponding solvent.

### *C. elegans* development assays

Development assays were performed as described previously (Ravi and Singh 2026). Briefly, 15-20 gravid adult hermaphrodites were transferred to assay plates and allowed to lay eggs for 2 h, after which the adults were removed. For some experiments, adult animals were bleached to obtain eggs. The eggs were incubated at 20°C, and 96 h after egg laying, animals were scored as L1/L2, L3, L4, or late L4/adult. For assays involving the slowly developing *pyr-1(cu8)* and *pyr-1(jsn27)* mutants, all animals, including the N2 controls, were scored at 108 h after egg laying. Representative images were captured at the time of scoring. At least three independent experiments (biological replicates) were performed for each condition. For RNAi assays, the progeny of animals grown on the corresponding RNAi bacteria were scored.

### Forward genetic screen for FUdR-resistant mutants

Ethyl methanesulfonate (EMS) mutagenesis was performed using N2 animals as described previously (Gokul and Singh 2022). Approximately 2,500 synchronized late L4 larvae were treated with 50 mM EMS for 4 h and then washed three times with M9 buffer. The washed animals (P0 generation) were then transferred to 9 cm NGM plates containing *E. coli* OP50 and allowed to lay eggs (F1 progeny) overnight. The P0 animals were washed away with M9 buffer the next morning, while the F1 eggs remained attached to the bacterial lawn, and the F1 animals were allowed to grow to adulthood. The adult F1 animals were bleached to obtain F2 eggs. The F2 eggs were transferred to NGM plates seeded with *E. coli* OP50 and containing 50 µM FUdR and incubated at 20°C for 72 h. The plates were then screened for animals that had developed to the L4 or adult stages. Approximately 100,000 haploid genomes were screened from two independent screens. The isolated mutants were backcrossed six times with the parental N2 strain before analysis.

To identify mutants with dominant FUdR resistance, the backcrossed mutant hermaphrodites were crossed with N2 males and transferred to NGM plates containing 50 µM FUdR. The hermaphrodites were allowed to lay eggs overnight, and the development of the progeny was assessed after 72 h at 20°C. Resistance was classified as dominant when the cross progeny developed to the L4 stage or adulthood.

### Whole-genome sequencing and data analysis

Genomic DNA was isolated as described previously (Ravi et al. 2023). Briefly, the mutant animals were grown at 20°C on NGM plates seeded with *E. coli* OP50 until starvation. The animals were rinsed off the plates with M9 buffer, washed three times, incubated in M9 buffer with rotation for 2 h to eliminate food from the intestine, and washed three times again with M9 buffer. Genomic DNA extraction was performed using the Gentra Puregene Kit (Qiagen, Netherlands). Libraries were prepared following a standard Illumina protocol and sequenced on an Illumina NovaSeq 6000 platform to generate 150-bp paired-end reads. Library preparation and WGS were performed at Neuberg Diagnostics Private Limited, Ahmedabad, India.

The whole-genome sequence data were analyzed using the Galaxy platform (https://usegalaxy.org/) as described previously (Ghosh and Singh 2026b; Ghosh and Singh 2026a). The forward and reverse FASTQ reads, the *C. elegans* reference genome FASTA file (ce11M.fa), and the gene annotation file (SnpEff4.3 WBcel235.86) were used as inputs for the Galaxy workflow. The low-quality ends of the FASTQ reads were trimmed using the Sickle tool. The trimmed reads were mapped to the reference genome using the BWA-MEM tool. Duplicate reads were filtered using the MarkDuplicates tool. The variants were then detected using the FreeBayes tool, which identifies small polymorphisms including single-nucleotide polymorphisms, insertions and deletions, multinucleotide polymorphisms, and complex events smaller than the length of a short-read alignment. The variants common to the different mutants were subtracted, and the SnpEff4.3 WBcel235.86 annotation file was used to annotate the remaining variants and to predict their effects on the protein sequence. Linkage maps were generated from the resulting variants, and the protein-coding genes carrying mutations within the linked regions were identified as the candidate genes. The candidate gene was confirmed by RNAi knockdown in the mutants.

### RNA interference

RNAi was performed by feeding nematodes *E. coli* strain HT115(DE3) expressing double-stranded RNA targeting the gene of interest. *E. coli* carrying the appropriate vectors were grown in LB broth containing ampicillin (100 μg/mL) at 37°C overnight. The optical density at 600 nm (OD600) was measured for all cultures, and the cultures were adjusted to an OD600 of 2.4 before seeding onto RNAi plates (NGM plates containing 100 μg/mL ampicillin and 3 mM isopropyl β-D-thiogalactoside), prepared with and without FUdR. The seeded plates were incubated at 37°C overnight to allow the bacteria to grow. Wild-type N2 and mutant animals were first synchronized on RNAi plates without FUdR and allowed to develop at 20°C for 3 days. The gravid adults obtained from these RNAi plates were transferred to the corresponding RNAi plates containing 50 µM FUdR and allowed to lay eggs for 2 h. The gravid adults were removed, and the eggs were allowed to develop at 20°C for 96 h before the developmental stages were scored. The animals scored were therefore the progeny of adults that had themselves developed on the RNAi bacteria. The *pyr-1* and *tyms-1* RNAi clones were from the Ahringer RNAi library and were verified by sequencing. The empty vector L4440 was used as the EV RNAi control.

### Preparation of kanamycin-killed *E. coli* OP50

Bacterial killing was performed as described previously (Gahlot et al. 2026). Briefly, *E. coli* OP50 was cultured in 50 mL LB broth at 37°C for 24 h. The culture was then centrifuged at 3,000 × g for 30 min to pellet the bacterial cells. The supernatant was discarded, and the bacterial pellet was resuspended in 100 mL of autoclaved water containing 250 µg/mL kanamycin. The suspension was distributed equally into two 250 mL flasks and incubated with shaking at 37°C for an additional 24 h. To confirm bacterial killing, a 1-mL aliquot of the bacterial suspension was collected, washed three times with sterile water, and plated on an LB agar plate. The plate was incubated at 37°C for 24 h and checked for viable colonies after incubation. If no colonies were detected, the bacteria were considered effectively killed and stored at 4°C. Before use, the killed bacterial culture was washed three times with 100 mL of sterile water to remove residual kanamycin, then concentrated 20-fold before seeding onto NGM plates.

### FUdR toxicity assays in HeLa cells

HeLa cells were cultured in complete minimum essential medium (MEM) supplemented with 10% fetal bovine serum and 1% penicillin-streptomycin at 37°C in a humidified 5% CO_2_ atmosphere.

For the dose-response assay, approximately 50,000 cells were seeded per well in a 24-well plate and treated with the indicated concentrations of FUdR for 72 h. Cell viability was assessed by the trypan blue exclusion assay. Briefly, the cells were harvested by brief trypsinization followed by neutralization in complete medium and centrifugation. The cell pellet was resuspended in complete medium and mixed with 0.4% trypan blue dye in a 1:1 ratio. The live and dead cells were counted using the Countess Automated Cell Counter.

For the supplementation assays, 5,000-6,000 cells were seeded per well in 96-well plates containing phenol red-free MEM and treated with 5 μM FUdR in the presence or absence of 500 μM adenine, cytosine, thymine, uracil, or guanosine, each tested individually, for 72 h. Cell viability was then assessed using the MTT Cell Proliferation Assay Kit (Invitrogen, #V13154) according to the manufacturer’s instructions. Briefly, MTT stock solution (12 mM) was added to each well to obtain a final concentration of 1.2 mM. The plates were incubated for 4 h, after which the formazan crystals were solubilized, and absorbance was measured at 540 nm using a POLARstar Omega microplate reader (BMG Labtech).

### Quantification and statistical analysis

Statistical analyses were performed with Prism 8 (GraphPad) as described earlier (Ghosh and Singh 2024). Data are presented as the mean ± standard deviation (SD). Statistical analysis was done using ordinary one-way ANOVA followed by Dunnett’s multiple comparisons test. In the figures, asterisks (*) denote statistical significance as follows: \**P* < 0.05; \*\**P* < 0.01; and \*\*\**P* < 0.001, as compared with the appropriate controls. All experiments were performed at least three times.

## Acknowledgments

We thank the Caenorhabditis Genetics Center [funded by the NIH Office of Research Infrastructure Programs (P40 OD010440)] for providing strains used in this study. We thank Annesha Ghosh for providing the *pyr-1(jsn27)* mutant.

## Author Contributions

S.G. and J.S. conceived the study and designed the experiments. S.G. performed the *C. elegans* experiments. A.P. performed and analyzed the HeLa cell experiments, which were supervised by S.D. S.G. and J.S. analyzed the data and wrote the manuscript.

## Data availability

Whole-genome sequencing data for the JSJ22-JSJ26 strains have been deposited in the Sequence Read Archive under BioProject ID PRJNA1584632. All other data generated or analyzed in this study are provided within the manuscript and its supplementary files.

## Supplementary Figures

**Supplementary Figure 1.**
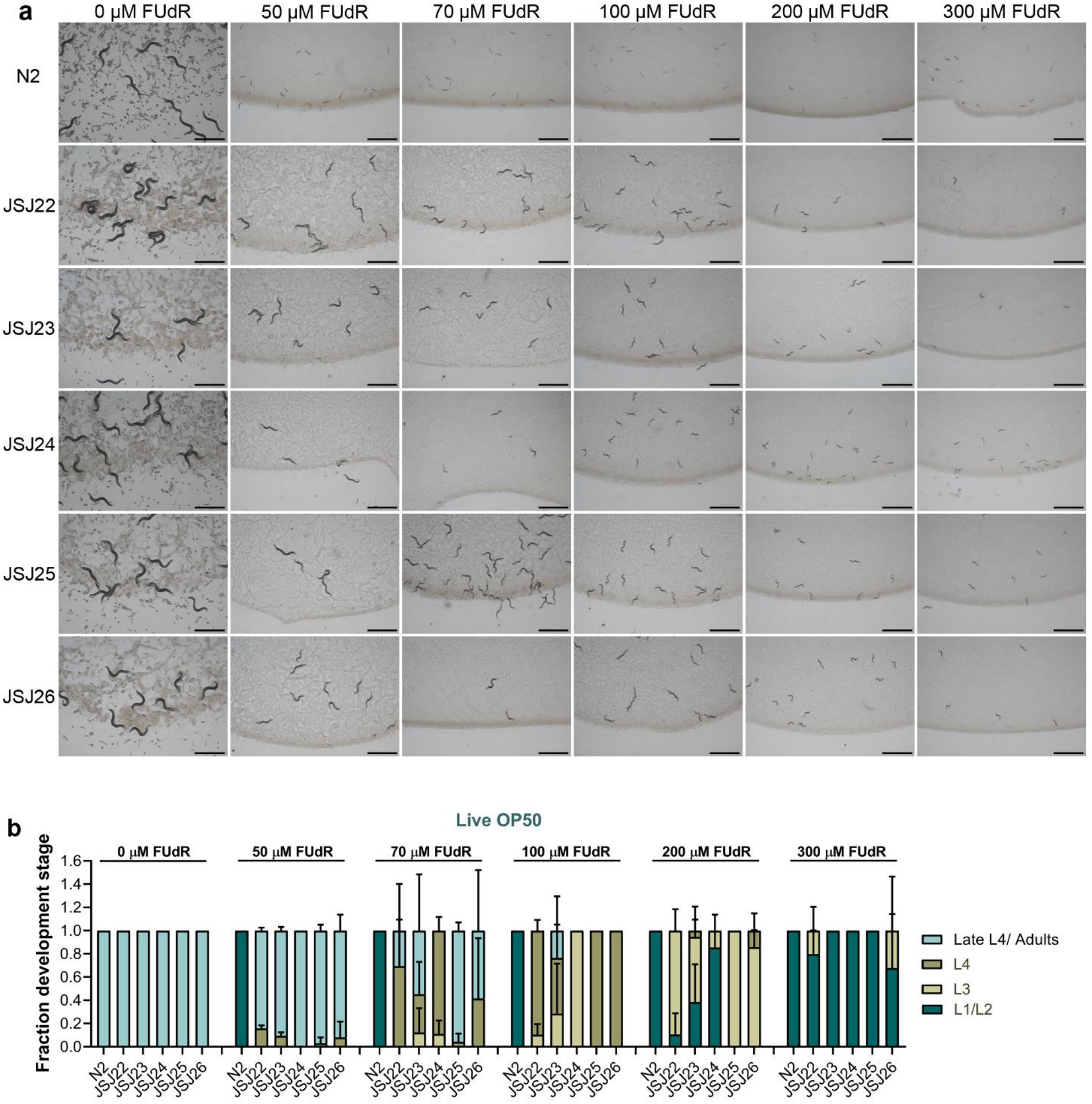
The isolated mutants are highly resistant to FUdR. (a) Representative images of N2 and mutant animals grown at the indicated concentrations of FUdR on an *E. coli* OP50 diet 96 h after egg laying at 20°C. Scale bar = 1 mm. (b) Quantification of different developmental stages of N2 and mutant animals grown at the indicated concentrations of FUdR on an *E. coli* OP50 diet 96 h after egg laying at 20°C (*n* = 3 biological replicates; animals per condition > 100 from three independent biological replicates). Error bars represent the mean ± SD.

**Supplementary Figure 2.**
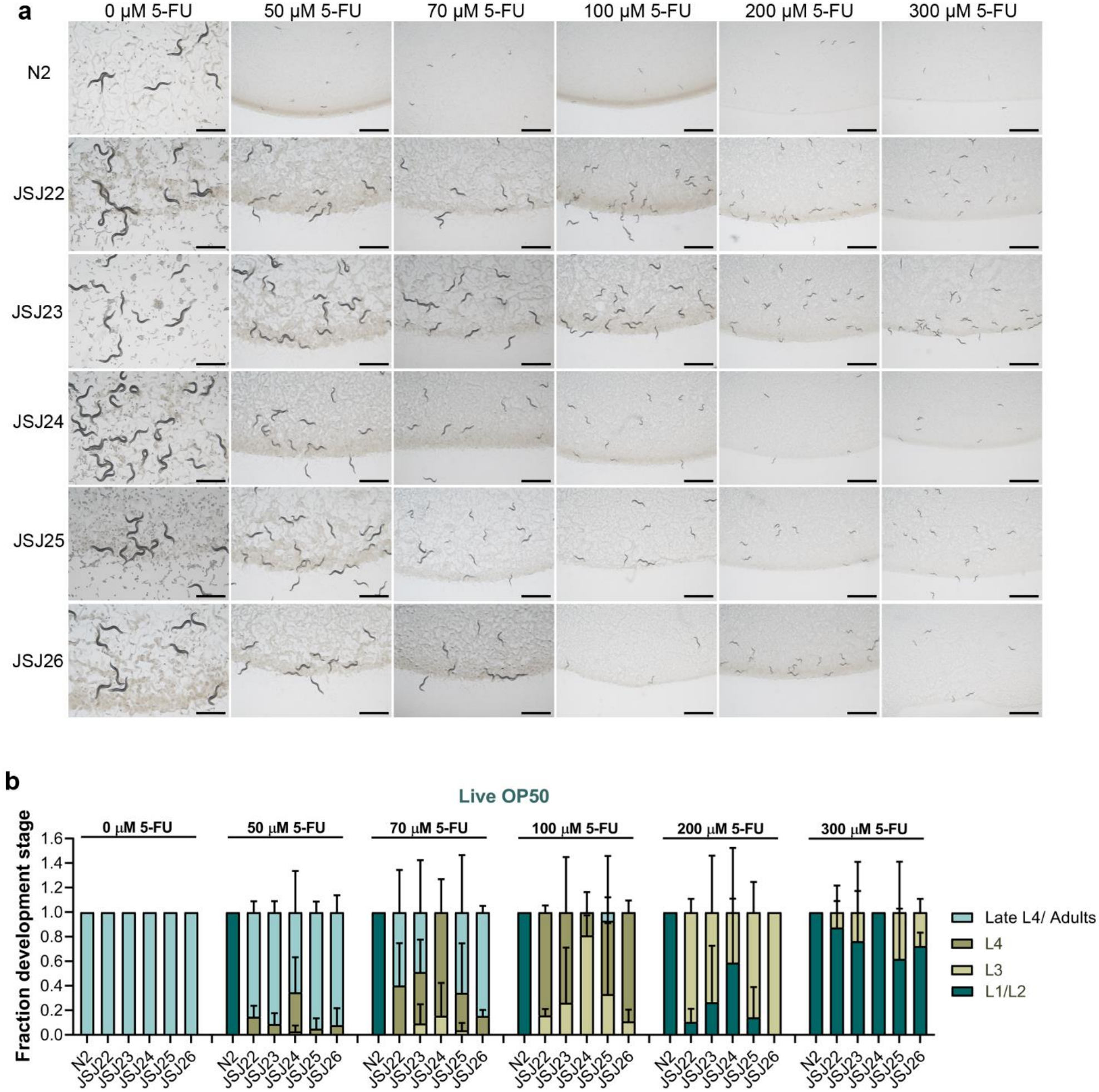
The isolated mutants are highly resistant to 5-FU. (a) Representative images of N2 and mutant animals grown at the indicated concentrations of 5-FU on an *E. coli* OP50 diet 96 h after egg laying at 20°C. Scale bar = 1 mm. (b) Quantification of different developmental stages of N2 and mutant animals grown at the indicated concentrations of 5-FU on an *E. coli* OP50 diet 96 h after egg laying at 20°C (*n* = 3 biological replicates; animals per condition > 100 from three independent biological replicates). Error bars represent the mean ± SD.

**Supplementary Figure 3.**
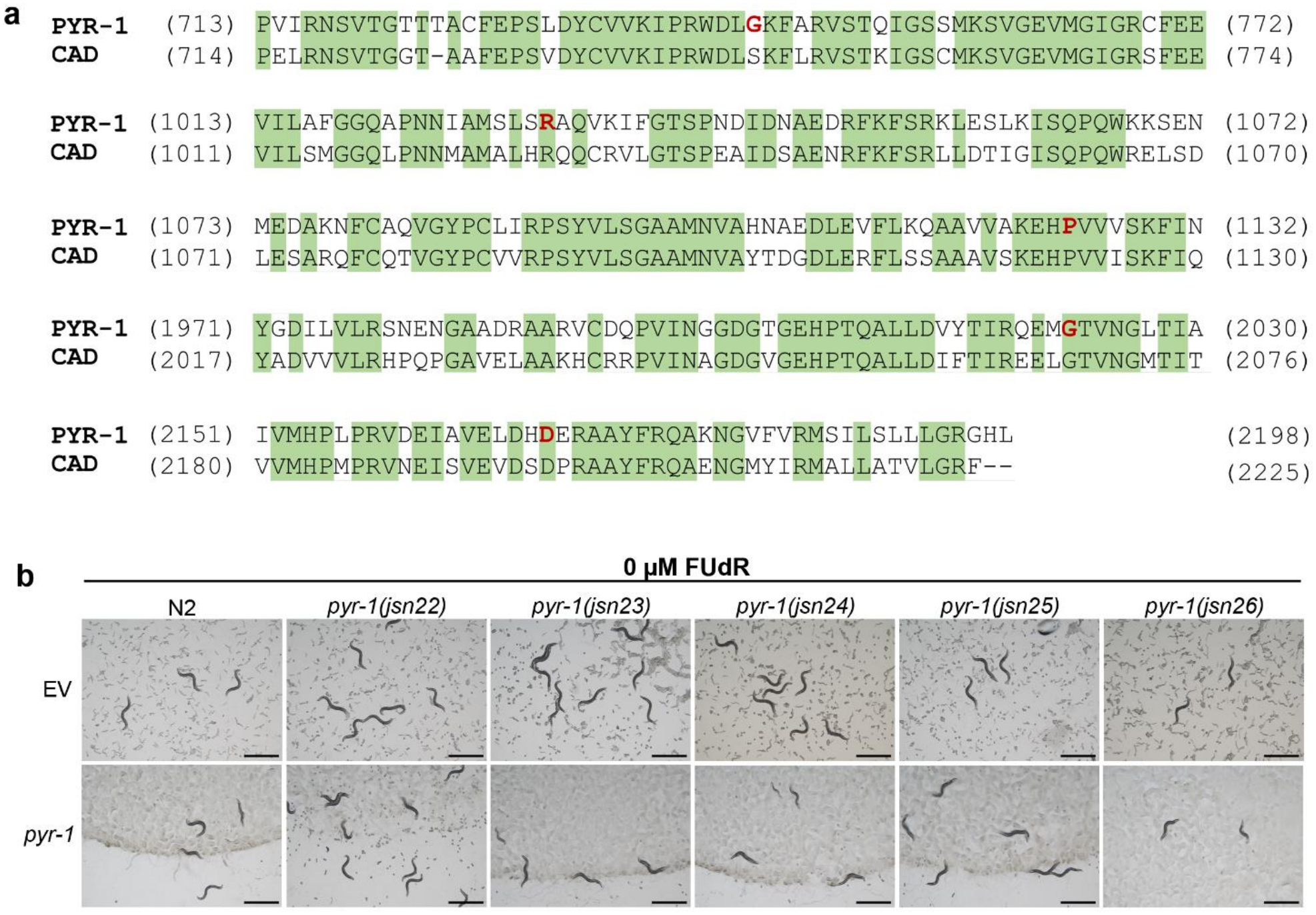
Conservation of the PYR-1 residues altered in the FUdR-resistant mutants and development of animals subjected to *pyr-1* RNAi without FUdR. (a) Alignment of selected regions of *C. elegans* PYR-1 and human CAD. Identical residues are highlighted in green; residues altered in the FUdR-resistant mutants are shown in red. (b) Representative images of N2 and mutant animals following RNAi against *pyr-1* 96 h after egg laying at 20°C. Animals grown on empty vector (EV) RNAi control are shown for comparison. Scale bar = 1 mm.

**Supplementary Figure 4.**
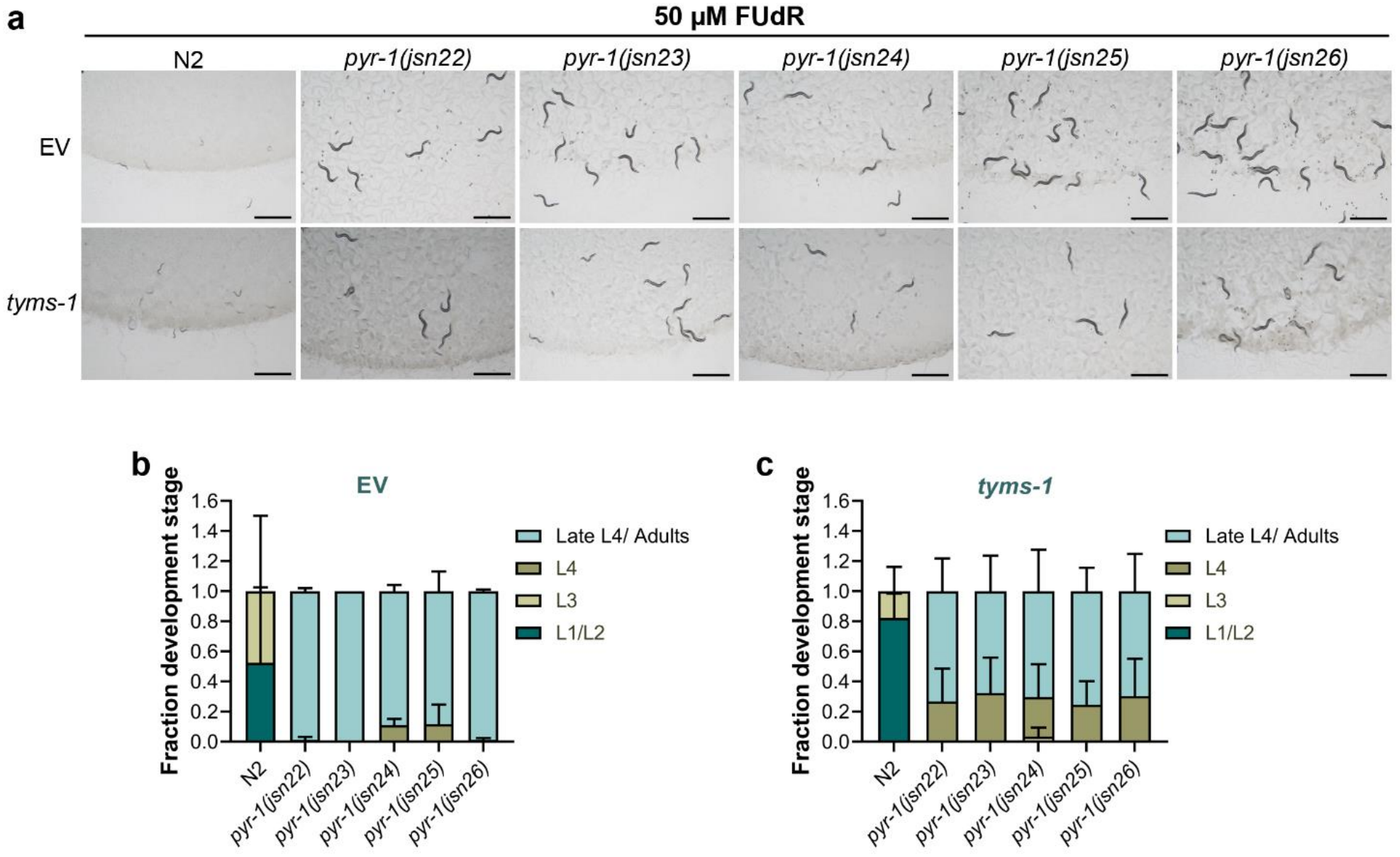
FUdR resistance in *pyr-1* mutants persists upon *tyms-1* knockdown. (a) Representative images of N2 and mutant animals on 50 µM FUdR following RNAi against *tyms-1* 96 h after egg laying at 20°C. Animals grown on empty vector (EV) RNAi control are shown for comparison. Scale bar = 1 mm. (b-c) Quantification of different developmental stages of N2 and mutant animals on 50 µM FUdR following growth on EV RNAi control (b) and *tyms-1* RNAi (c), scored 96 h after egg laying at 20°C (*n* = 3 biological replicates; animals per condition > 100 from three independent biological replicates). The EV RNAi control data are the same as those shown in Fig. 2d, because these experiments were performed together. Error bars represent the mean ± SD.

**Supplementary Figure 5.**
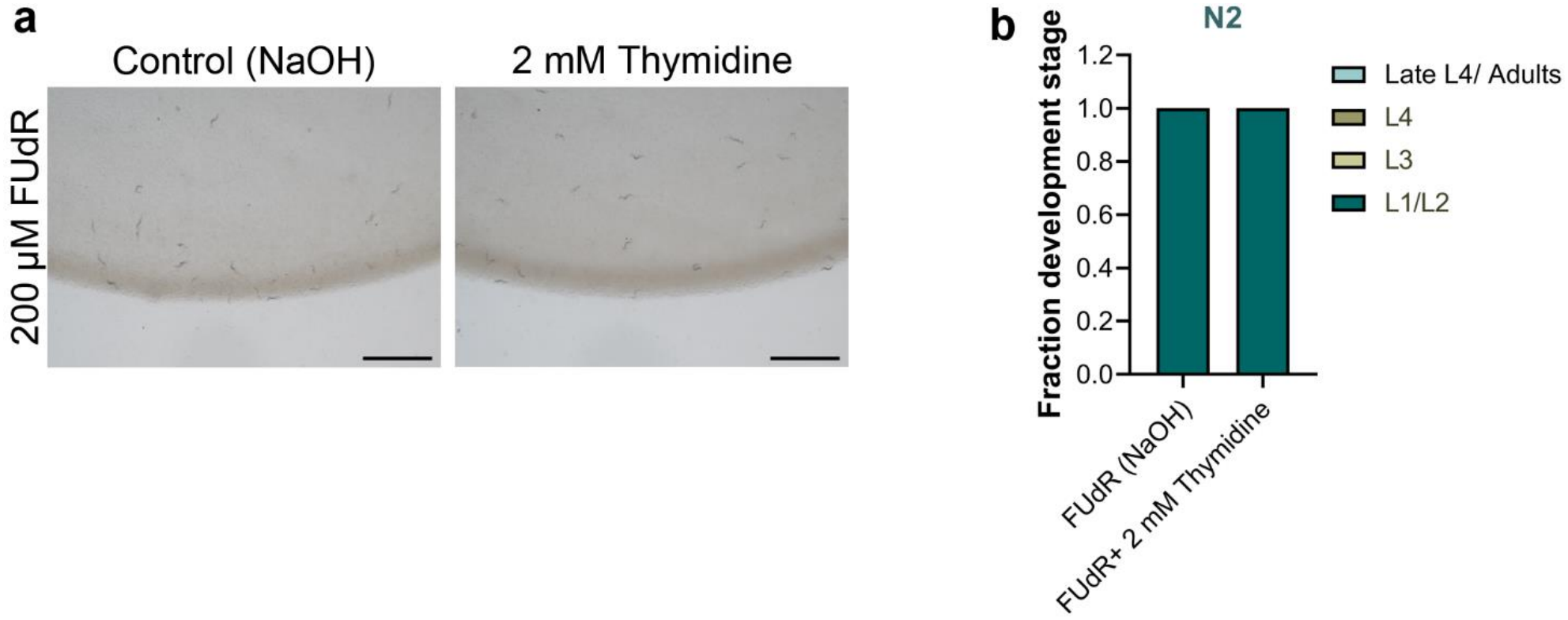
Thymidine supplementation does not reduce FUdR toxicity. (a) Representative images of N2 animals on plates containing 200 µM FUdR supplemented with 2 mM thymidine, 96 h after egg laying at 20°C. NaOH was used as the vehicle control. Scale bar = 1 mm. (b) Quantification of different developmental stages of N2 animals on plates containing 200 µM FUdR supplemented with 2 mM thymidine 96 h after egg laying at 20°C (*n* = 3 biological replicates; animals per condition > 100 from three independent biological replicates). Error bars represent the mean ± SD.

**Supplementary Figure 6.**
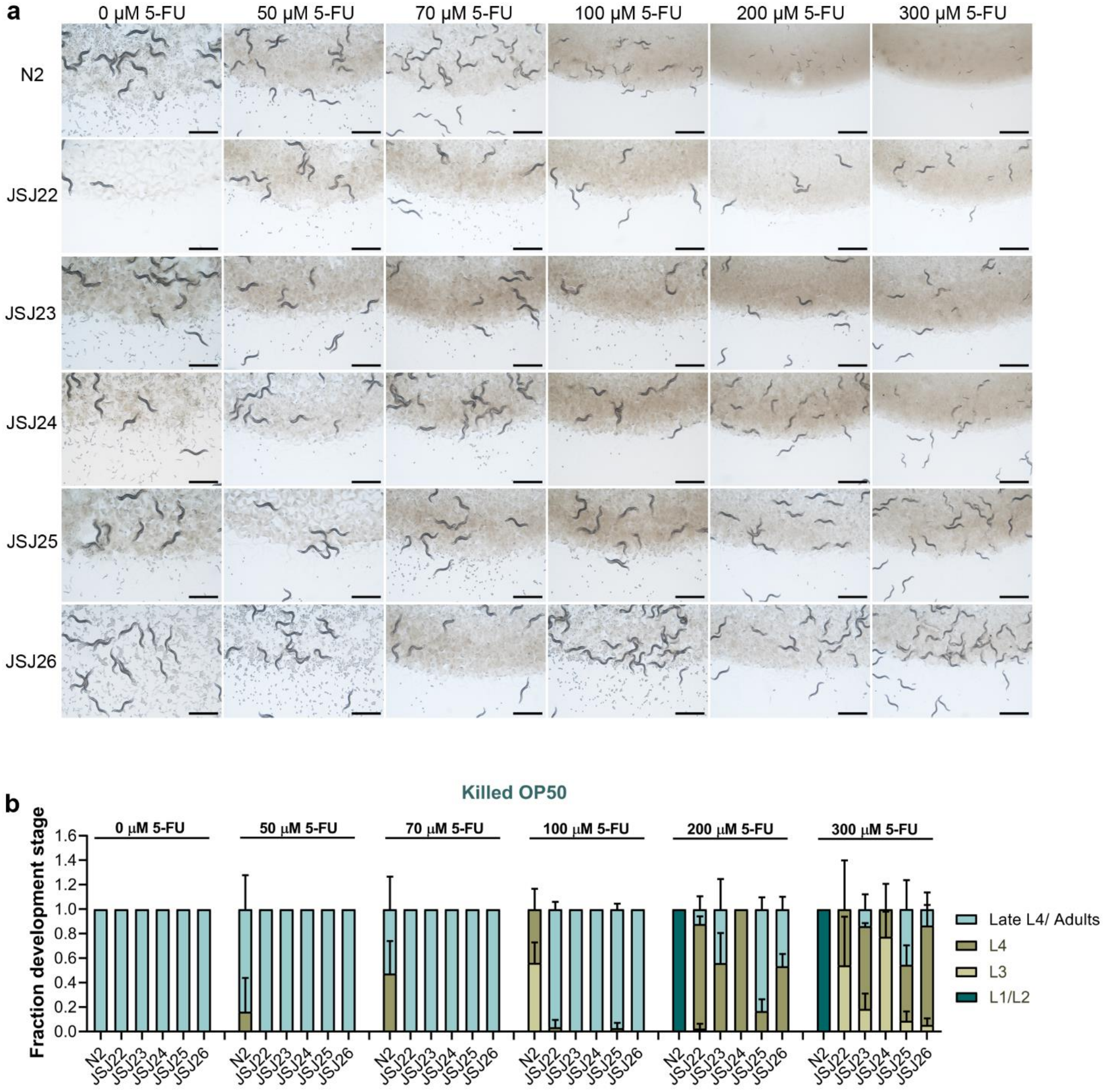
5-FU remains toxic on killed *E. coli* OP50, and *pyr-1* mutants retain resistance. (a) Representative images of N2 and mutant animals grown on plates containing the indicated concentrations of 5-FU and seeded with kanamycin-killed *E. coli* OP50, 96 h after egg laying at 20°C. Scale bar = 1 mm. (b) Quantification of different developmental stages of N2 and mutant animals grown on plates containing the indicated concentrations of 5-FU and seeded with kanamycin-killed *E. coli* OP50, 96 h after egg laying at 20°C (*n* = 3 biological replicates; animals per condition > 100 from three independent biological replicates). Error bars represent the mean ± SD.

## References

Ben-Sahra I, Howell JJ, Asara JM, Manning BD. 2013. Stimulation of de novo pyrimidine synthesis by growth signaling through mTOR and S6K1. Science. 339(6125):1323–1328. 10.1126/science.1228792

Bertholee D, Maring JG, van Kuilenburg ABP. 2017. Genotypes Affecting the Pharmacokinetics of Anticancer Drugs. Clin Pharmacokinet. 56(4):317–337. 10.1007/s40262-016-0450-z

Biswas S et al. 2025. Combining drugs that bypass p53 to treat TP53-mutated leukemias. Blood Adv. 9(24):6410–6424. 10.1182/bloodadvances.2025016683

Capitain O et al. 2008. The influence of fluorouracil outcome parameters on tolerance and efficacy in patients with advanced colorectal cancer. Pharmacogenomics J. 8(4):256–267. 10.1038/sj.tpj.6500476

Chalabi-Dchar M et al. 2021. A novel view on an old drug, 5-fluorouracil: an unexpected RNA modifier with intriguing impact on cancer cell fate. NAR Cancer. 3(3):zcab032. 10.1093/narcan/zcab032

Chen J-K et al. 2024. An RNA damage response network mediates the lethality of 5-FU in colorectal cancer. Cell Rep Med. 5(10):101778. 10.1016/j.xcrm.2024.101778

Del Caño-Ochoa F, Ramón-Maiques S. 2021. Deciphering CAD: Structure and function of a mega-enzymatic pyrimidine factory in health and disease. Protein Sci A Publ Protein Soc. 30(10):1995–2008. 10.1002/pro.4158

Franks DM et al. 2006. C. elegans pharyngeal morphogenesis requires both de novo synthesis of pyrimidines and synthesis of heparan sulfate proteoglycans. Dev Biol. 296(2):409–420. 10.1016/j.ydbio.2006.06.008

Gahlot S, Subodh null, Singh J. 2026. Bacterial metabolism of tryptophan causes toxicity in Caenorhabditis elegans that is alleviated by sugar supplementation. FEBS J. 293(9):2732–2752. 10.1111/febs.70379

García-González AP et al. 2017. Bacterial Metabolism Affects the C. elegans Response to Cancer Chemotherapeutics. Cell. 169(3):431–441.e8. 10.1016/j.cell.2017.03.046

Ghosh A, Singh J. 2024. Translation initiation or elongation inhibition triggers contrasting effects on Caenorhabditis elegans survival during pathogen infection. mBio. 15(11):e02485–24. 10.1128/mbio.02485-24

Ghosh A, Singh J. 2026a. RNA methyltransferase CMTR-1 inhibition activates a GATA transcription factor-mediated protective immune response. PLOS Pathog. 22(6):e1014375. 10.1371/journal.ppat.1014375

Ghosh A, Singh J. 2026b. Deubiquitinase USP-14 regulates intestinal distension-induced immunity via Wnt/β-catenin signaling in C. elegans. Genetics. 234(3):iyag195. 10.1093/genetics/iyag195

Ghoshal K, Jacob ST. 1994. Specific inhibition of pre-ribosomal RNA processing in extracts from the lymphosarcoma cells treated with 5-fluorouracil. Cancer Res. 54(3):632–636

Gmeiner WH, Okechukwu CC. 2023. Review of 5-FU resistance mechanisms in colorectal cancer: clinical significance of attenuated on-target effects. Cancer Drug Resist. 6(2):257–272. 10.20517/cdr.2022.136

Gokul G, Singh J. 2022. Dithiothreitol causes toxicity in C. elegans by modulating the methionine–homocysteine cycle. eLife. 11:e76021. 10.7554/eLife.76021

Graves LM et al. 2000. Regulation of carbamoyl phosphate synthetase by MAP kinase. Nature. 403(6767):328–332. 10.1038/35002111

Hoff PM, Lassere Y, Pazdur R. 1999. Tegafur/Uracil + Calcium Folinate in Colorectal Cancer. Drugs. 58(3):77–83. 10.2165/00003495-199958003-00011

Hoskins J, Scott Butler J. 2007. Evidence for distinct DNA- and RNA-based mechanisms of 5-fluorouracil cytotoxicity in Saccharomyces cerevisiae. Yeast. 24(10):861–870. 10.1002/yea.1516

Jiang H-S et al. 2026. Uridine 5’-monophosphate (UMP) synthesis connects nucleotide metabolism to programmed cell death in C. elegans. Cell Death Differ. 33(1):25–37. 10.1038/s41418-025-01564-x

Ke W et al. 2020. Dietary serine-microbiota interaction enhances chemotherapeutic toxicity without altering drug conversion. Nat Commun. 11(1):2587. 10.1038/s41467-020-16220-w

Kim S et al. 2009. Functional analysis of pyrimidine biosynthesis enzymes using the anticancer drug 5-fluorouracil in Caenorhabditis elegans. FEBS J. 276(17):4715–4726. 10.1111/j.1742-4658.2009.07168.x

Kufe DW, Major PP. 1981. 5-Fluorouracil incorporation into human breast carcinoma RNA correlates with cytotoxicity. J Biol Chem. 256(19):9802–9805. 10.1016/S0021-9258(19)68695-3

Li G, Li D, Wang T, He S. 2021. Pyrimidine Biosynthetic Enzyme CAD: Its Function, Regulation, and Diagnostic Potential. Int J Mol Sci. 22(19):10253. 10.3390/ijms221910253

Longley DB, Harkin DP, Johnston PG. 2003. 5-fluorouracil: mechanisms of action and clinical strategies. Nat Rev Cancer. 3(5):330–338. 10.1038/nrc1074

Ma J et al. 2025. Cleavage of CAD by caspase-3 determines the cancer cell fate during chemotherapy. Nat Commun. 16(1):5006. 10.1038/s41467-025-60144-2

Offer SM, Diasio RB. 2016. Is It Finally Time for a Personalized Medicine Approach for Fluorouracil-Based Therapies? J Clin Oncol Off J Am Soc Clin Oncol. 34(3):205–207. 10.1200/JCO.2015.64.2546

Parker WB, Cheng YC. 1990. Metabolism and mechanism of action of 5-fluorouracil. Pharmacol Ther. 48(3):381–395. 10.1016/0163-7258(90)90056-8

Piškur J, Kolbak D, Søndergaard L, Pedersen MB. 1993. The dominant mutation Suppressor of black indicates that de novo pyrimidine biosynthesis is involved in the Drosophila tan pigmentation pathway. Mol Gen Genet MGG. 241(3):335–340. 10.1007/BF00284686

Ravi, Kumar A, Bhattacharyya S, Singh J. 2023. Thiol reductive stress activates the hypoxia response pathway. EMBO J. 42(22):EMBJ2023114093. 10.15252/embj.2023114093

Ravi, Singh J. 2026. Protection from thiol reductive stress through an autoinhibitory hypoxia response pathway in Caenorhabditis elegans. Genetics. 232(4):iyag018. 10.1093/genetics/iyag018

Reyes P, Heidelberger C. 1965. Fluorinated Pyrimidines XXVI. Mammalian Thymidylate Synthetase: Its Mechanism of Action and Inhibition by Fluorinated Nucleotides. Mol Pharmacol. 1(1):14–30. 10.1016/S0026-895X(25)14702-0

Robitaille AM et al. 2013. Quantitative phosphoproteomics reveal mTORC1 activates de novo pyrimidine synthesis. Science. 339(6125):1320–1323. 10.1126/science.1228771

Sakamoto E et al. 2007. Orotate phosphoribosyltransferase expression level in tumors is a potential determinant of the efficacy of 5-fluorouracil. Biochem Biophys Res Commun. 363(1):216–222. 10.1016/j.bbrc.2007.08.164

Santi DV, McHenry CS, Sommer H. 1974. Mechanism of interaction of thymidylate synthetase with 5-fluorodeoxyuridylate. Biochemistry. 13(3):471–481. 10.1021/bi00700a012

Scott TA et al. 2017. Host-Microbe Co-metabolism Dictates Cancer Drug Efficacy in C. elegans. Cell. 169(3):442–456.e18. 10.1016/j.cell.2017.03.040

Shin J et al. 2023. Allosteric regulation of CAD modulates de novo pyrimidine synthesis during the cell cycle. Nat Metab. 5(2):277–293. 10.1038/s42255-023-00735-9

Simmons AJ, Rawls JM, Piškur J, Davidson JN. 1999. A mutation that uncouples allosteric regulation of carbamyl phosphate synthetase in *Drosophila*. J Mol Biol. 287(2):277–285. 10.1006/jmbi.1999.2618

Singh J. 2021. Harnessing the power of genetics: fast forward genetics in Caenorhabditis elegans. Mol Genet Genomics. 296(1):1–20. 10.1007/s00438-020-01721-6

Vodenkova S et al. 2020. 5-fluorouracil and other fluoropyrimidines in colorectal cancer: Past, present and future. Pharmacol Ther. 206:107447. 10.1016/j.pharmthera.2019.107447

Wahl GM, Padgett RA, Stark GR. 1979. Gene amplification causes overproduction of the first three enzymes of UMP synthesis in N-(phosphonacetyl)-L-aspartate-resistant hamster cells. J Biol Chem. 254(17):8679–8689. 10.1016/S0021-9258(19)86945-4

Walter M, Herr P. 2022. Re-Discovery of Pyrimidine Salvage as Target in Cancer Therapy. Cells. 11(4):739. 10.3390/cells11040739

Yoshida M, Hoshi A, Kuretani K. 1980. The difference in mechanism of action of 5-fluorouracil and its nucleosides in L5178y cells. J Pharmacobiodyn. 3(8):374–379. 10.1248/bpb1978.3.374

